# Emergent structural memory protects bacterial biofilms from periodic stress

**DOI:** 10.64898/2026.12.21.775830

**Authors:** Sounok Ghosh, Alison E. Patteson, Antun Skanata

## Abstract

Bacterial biofilms balance a fundamental tradeoff: investing in extracellular polymeric substances (EPS) protects the community against stress but carries a cost. How biofilms navigate this tradeoff in environments that alternate between stressful and growth conditions remains poorly understood. Here we present a two-dimensional model of biofilm growth in which individual bacteria allocate their resources between division and EPS production based on local resource availability. We compare two strategies, wild-type (WT) growth, which favors division, and an EPS-overproducing strategy, under periodic stress that removes bacteria lacking EPS protection. While the WT strategy has a large growth advantage in the absence of stress, repeated perturbations drive a progressive restructuring of WT biofilms that increases their EPS content and reduces recovery times. This restructuring constitutes a form of structural memory: it is accumulated at the level of the biofilm through stress alone, and decays exponentially between stress events. Under frequent stress, structural memory caps the fitness cost of the WT strategy relative to EPS overexpression, while preserving the WT growth advantage during long stress-free intervals. Our results identify a collective non-genetic tolerance mechanism in biofilms and suggest that structural memory adds to selection pressures for WT strategies in fluctuating environments.

## INTRODUCTION

Bacterial biofilms are structured communities of cells held together and protected by extracellular polymeric substances (EPS) [1, 2]. Biofilms are central to many chronic bacterial infections and are a primary source of antibiotic treatment failure [3–5]. Within a biofilm, genetically identical cells often differentiate into distinct subpopulations, giving rise to a division of labor that spatially and temporally shapes colony structure [6–8]. The EPS matrix helps protect the community against mechanical and chemical stresses such as washing, host immune responses, and drug treatments [9–11], and strains that invest more in EPS are typically more resistant to stress [12] but incur costs [13–15]. In environments that alternate between stressful and growth conditions, the benefit that EPS overproduction confers during stress must be weighed against its cost during growth periods. How biofilms balance this tradeoff when their environment changes remains an open question.

*Pseudomonas aeruginosa* (PA) is an opportunistic pathogen that causes a range of human infections and has been extensively studied in the context of antibiotic treatments [16, 17]. In mature PA biofilms cells divide near the oxygen-rich surface, while the interior is hypoxic and largely non-dividing [18]. In chronic infections PA also forms unattached aggregates, shaped by steep oxygen gradients [19, 20]. In both, slow-growing cells found in the interior are more likely tolerant to antibiotics than active cells at the periphery [21–24]. The PA biofilm matrix is built largely from two exopolysaccharides, Pel and Psl, whose production is controlled by the intracellular messenger cyclic-di-GMP [25, 26]. Notably, Psl production is favored in biofilms but not in well-mixed culture [27]. Rugose small colony variants (RSCVs) isolated from cystic fibrosis airways often carry mutations in the Wsp chemosensory system that elevate cyclic-di-GMP and drive simultaneous overexpression of pel and psl [28–31]. These variants tolerate antimicrobials and persist in infection [12, 30]. Biofilms, such as those of PA found in clinical settings, experience frequent and periodic stresses, such as antibiotic treatments or washing, which can strongly select for the RSCV type [32].

Here we present a model of surface-spreading biofilm growth that we applied to assess the tradeoffs during recovery in periodic stress conditions for two growth strategies corresponding to wild-type growth and EPS overexpression. In our model, spatial organization is achieved through resource-dependent specialization, producing structurally different biofilms for the two strategies. Through a structural order parameter, we characterize biofilm recovery after a stress event that results in the removal of exposed viable cells and find that recovery is indeed facilitated in biofilms with a higher EPS content. Under periodic stress, we observe biofilm restructuring that depends on stress history, is stably maintained over multiple stress events, and leads to a reduction in recovery times. This emergent structural memory persists for a number of generations, exponentially decays with time between stress events, and confers stress-protection without diverting resources to increased EPS production. Our results demonstrate that stress-driven remodeling alone can generate a form of collective memory in biofilms, that can act to modify selection pressures in fluctuating environments.

## RESULTS

### A minimal agent-based model links local resources to cell fate

We modeled two-dimensional biofilm growth on a lattice consisting of bacterial cells and EPS units, coupled to a resource field that encodes the available resource at each site expressed as a real number between 0 and 1 (SI Fig. S1 & Methods). At each time step a bacterium senses the concentration of the resource at its site and uses that information to bias its cellular decision to divide, produce EPS, or become dormant. This biasing is modeled through coupled Hill functions, where we assign a probability to each of these actions based on local resource concentration (SI Methods) [33]. Figure 1 shows two distinct biasing strategies that we refer to as wild-type (WT), in Fig. 1a, and EPS^+^, in Fig. 1b. These probability biases are sufficient to generate robustly different biofilm morphologies at late times, where a WT strategy (Fig. 1c) generates larger biofilms with a bacteria-rich outer dividing ring and an EPS-protected core, whereas the EPS^+^ strategy (Fig. 1d) results in smaller biofilms, with cells embedded throughout the EPS matrix.

**FIG. 1.**
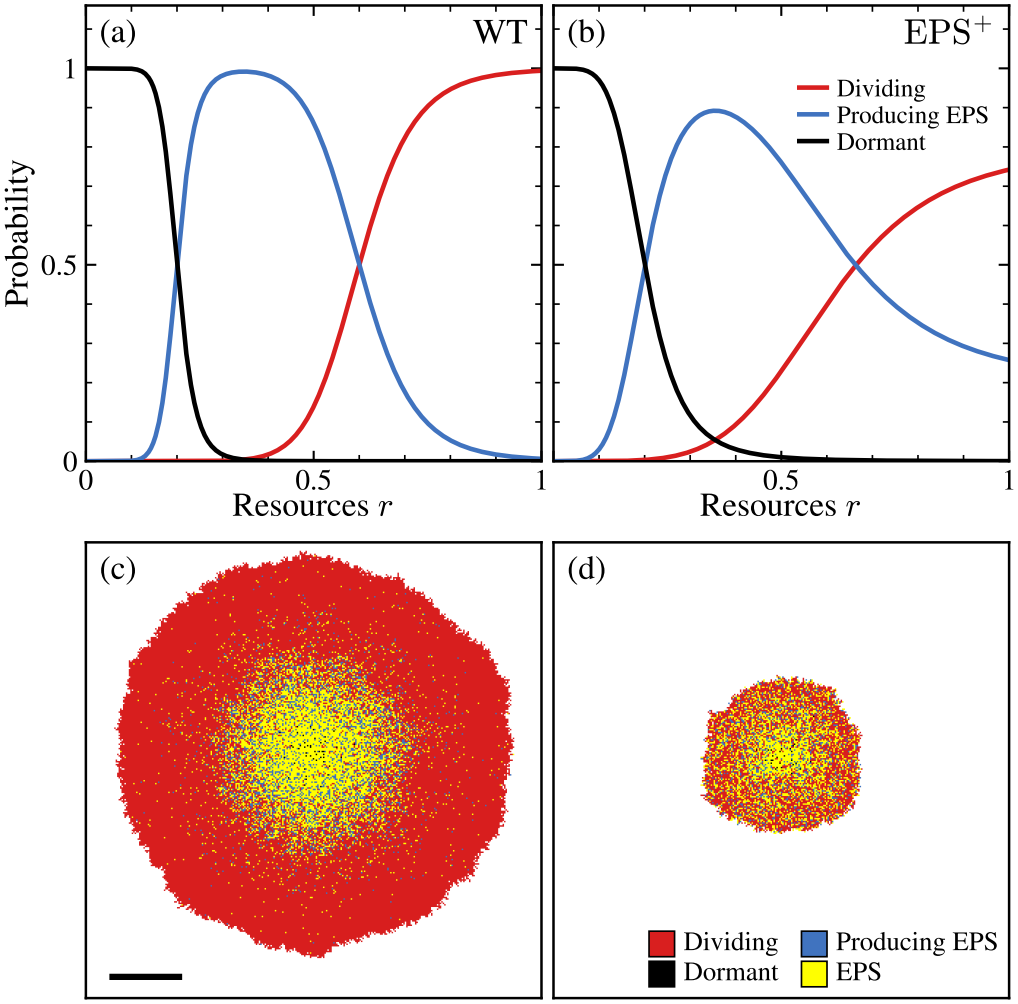
Resource-dependent strategies reproduce structurally different biofilm morphologies. (a),(b) Probability of a particular cellular decision (divide, produce EPS, or become dormant) as a function of the local resource concentration for (a) the wild type (WT) and (b) the EPS^+^ strategy. As the resource concentration decreases, the WT strategy sharply switches away from division and towards EPS production, whereas EPS^+^ gradually increases already elevated EPS production. (c),(d) Representative biofilm snapshots of (c) WT and (d) EPS^+^ strategies at late times. WT forms a bacteria-rich boundary around an EPS-rich core, and EPS^+^ forms a smaller colony, with bacterial cells embedded in the EPS matrix. Scale bar is 50 sites.

The average cell division time sets the unit of time in the simulation. At each timestep, every bacterium (i) senses the resource, (ii) makes a cellular decision, (iii) uptakes the amount of resource commensurate with the decision, and (iv) in the case of division or EPS production executes a shove, *i*.*e*. generates a random force chain that displaces each site along the chain outwards to make space available adjacent to the cell (SI Fig. S2). While the decision-making is enacted simultaneously for all bacteria, shoves are engaged at a random order throughout the biofilm, so a cell that has made a decision at one site might find itself at a different location by the time it can follow-through (SI Methods). This random ordering of shoves avoids lattice anisotropy due to fixed spatial ordering and models asynchronous cellular divisions while keeping the mean generation time fixed.

We simulated the growth of the WT and EPS^+^ strategies from a small inoculum on a resource-saturated substrate. Biofilm size, *R*, the radius of a circle with the same area as the biofilm, is shown in Fig. 2a as a function of time. Fig. 2b plots the instantaneous biofilm expansion rate *g* = *R*^−1^*dR/dt*. After 10 generations, both strategies approach exponential expansion, reflected in saturating *g*. The WT strategy contains a larger fraction of dividing cells at each timepoint, therefore resulting in a biofilm colony that consistently expands faster than EPS^+^. We also define a structural order parameter, the neighbor index *z*, which measures the average frequency of bacterial neighbors per bacterium (Fig. 2c). At late times the WT strategy carries a high value of *z*^*^ = 0.92 compared to *z*^*^ = 0.67 in EPS^+^, as EPS^+^ maintains a 23% larger EPS content than WT (SI Fig. S3). Both the neighbor index and the EPS to bacteria ratio saturate as the biofilm reaches a constant expansion rate; we call this regime steady-state expansion.

**FIG. 2.**
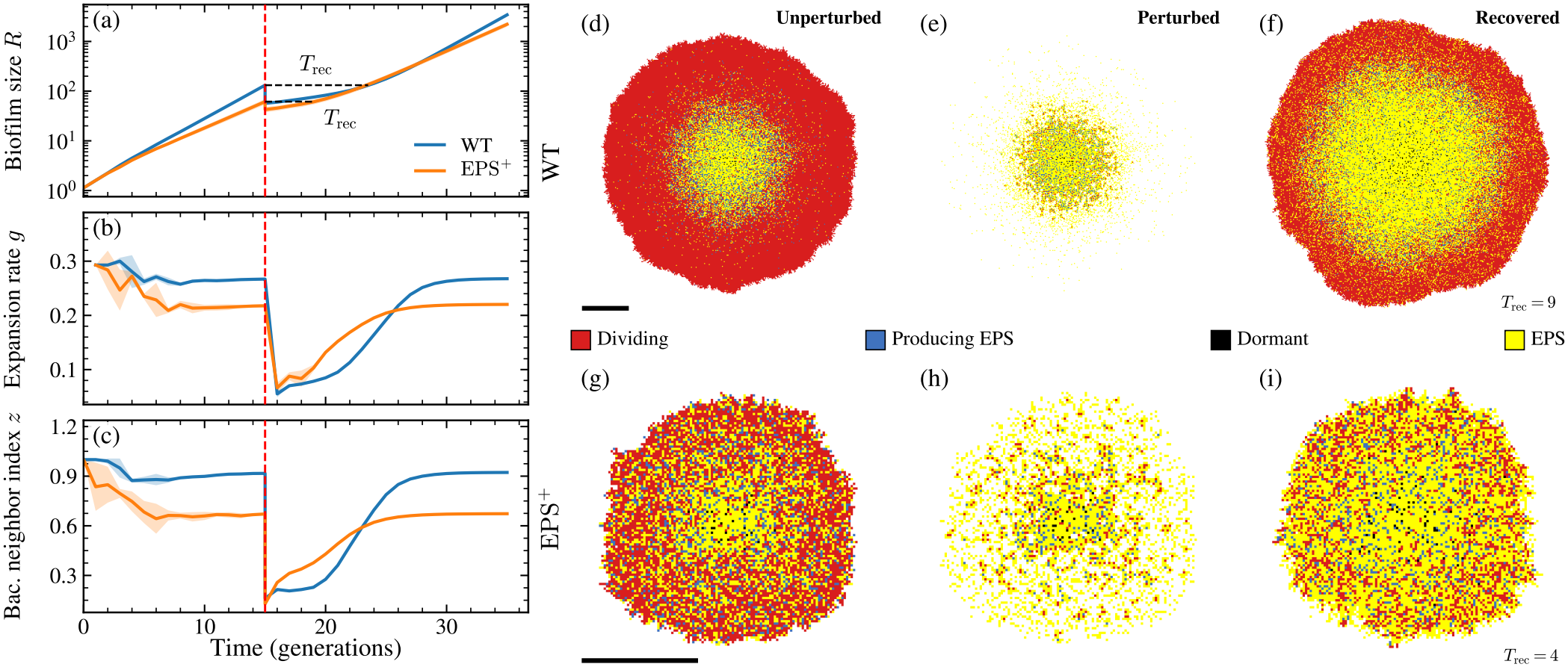
Biofilm growth dynamics and structure before and after a stress event. (a)–(c) Biofilm size, *R*, expansion rate, *g*, and structural index, *z*, for WT and EPS^+^ strategies, before and after a stress event marked by the vertical dashed line. Solid curves represent averages over three independent runs. Shaded areas correspond to standard errors. (d)–(i) Time slices of WT and EPS^+^ biofilms immediately before and after a stress event, and after recovery. Recovery times, *T*_*rec*_, in the lower right corner, denote the number of generations since the stress event in which the biofilms re-grow to their pre-perturbation size. (Scale bar, 50 sites)

### The dynamics of stress-induced biofilm recovery depend on growth strategy

After the biofilm has reached its steady-state, we apply an instantaneous stress perturbation in which bacteria that are anchored to fewer than *θ* nearest-neighbor EPS units are removed. The stress parameter *θ* sets the strength of the perturbation: larger values of *θ* correspond to stronger perturbations. This perturbation can represent mechanical stresses such as washing or shaking, and chemical stresses, such as exposure to toxins or antibiotics. Figure 2 shows the colony response for *θ* = 4. In the WT, the outer ring of dividing cells is stripped away, and the biofilm contracts to its inner core. In the EPS^+^, the perturbation leaves behind holes in the interior at locations of high local bacterial density. We define the recovery time *T*_*rec*_ as the time needed to regain the pre-perturbation radius. After a single perturbation, the WT takes about 9 generations, because it must rebuild its growth ring over a substrate that is already depleted. EPS^+^ recovers in about 4 generations, by way of filling holes through cellular divisions in its interior. The steep drop in *z* at the time of stress reflects the loss of cells exposed to the stress event, and its subsequent increase during recovery is driven by cellular division. At late times after the perturbation, both strategies have recovered their original morphologies and reached their respective steady states (Figs. 2b and 2c).

While the WT strategy in this model will maintain a growth advantage over the EPS^+^ in the absence of stress, we observed that the EPS^+^ strategy expands faster during the recovery period (Fig. 2b). Therefore, in clinical applications where antibiotics are introduced at fixed time intervals, repeated stress and recovery cycles may maintain the EPS^+^ strategy at a competitive advantage over the WT.

### Recovery from periodic stress strongly depends on stress intervals

Figure 3 shows the growth of WT and EPS^+^ strategies under periodic stress events for three different stress intervals *τ* . We initially grew the biofilm until it reached steady state, then applied *θ* = 4 perturbations at short (*τ* = 3), intermediate (*τ* = 7) and long (*τ* = 13) intervals. During the initial growth, WT outcompeted EPS^+^, whereas EPS^+^ held a competitive advantage over WT during stress and recovery cycles at all intervals. At long intervals, in the WT strategy we observe a repeated pattern of large contractions followed by full recovery. This is compared to the EPS^+^ strategy, which does not suffer through large cellular losses at each perturbation and therefore maintains faster growth on average. Interestingly, at intermediate intervals, in the WT strategy a large contraction in the previous perturbation cycle is followed by a small contraction in the subsequent perturbation. Equally surprising is that at short intervals, the WT biofilm on average continues to grow in size despite the stress being delivered at periods that are well below the WT recovery time.

**FIG. 3.**
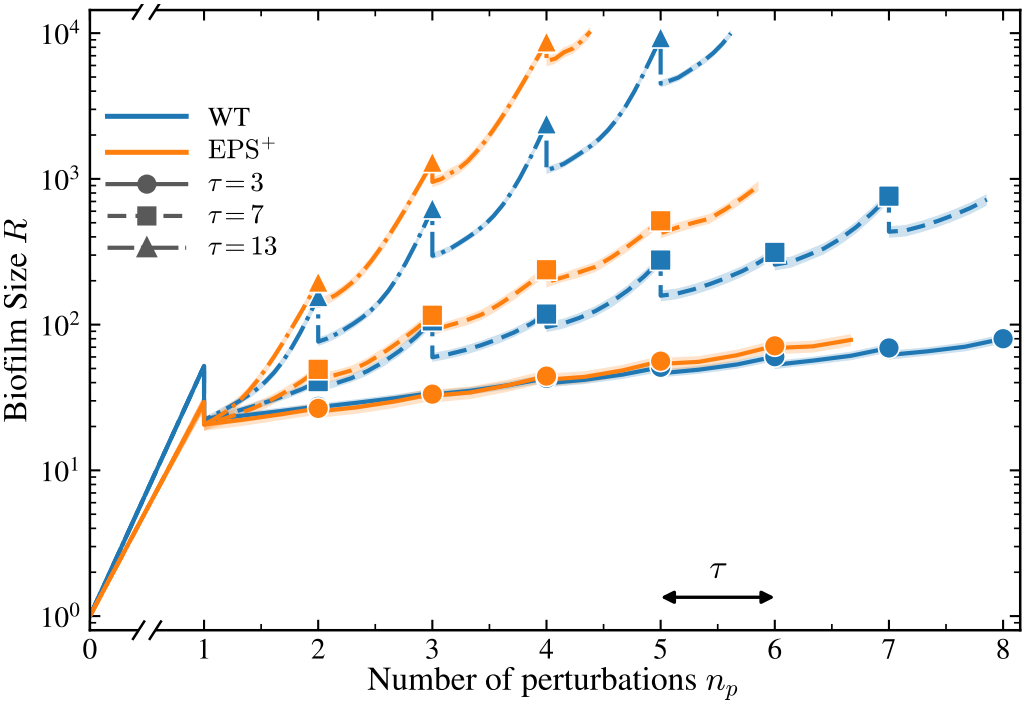
Biofilm recovery in periodic stress conditions shows stress-dependent recovery patterns. Biofilm size *R* versus time for the WT and EPS^+^ strategies under periodic perturbations of strength *θ* = 4, delivered at intervals *τ* = 3, 7, and 13. Curves represent averages over three independent runs. Shaded areas correspond to standard errors.

To explain these unusual recovery patterns that strongly depend on the stress interval, in Fig. 4 we plot the bacterial neighbor index, *z*, and the recovery times *T*_*rec*_ for the three stress intervals and two growth strategies. At all intervals, the bacterial neighbor index for both WT and EPS^+^ increases during the recovery period until its growth is interrupted by the next stress event (Fig. 4a–4c). We refer to the value of *z* at which the next stress event occurs as the pre-perturbation neighbor index,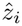, where *i* = {WT, EPS^+^ }. At short intervals (*τ* = 3), 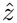 for both WT and EPS^+^ stabilizes well below their respective steady state values, *z*^*^. At intermediate intervals (*τ* = 7),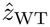fluctuates, whereas at long intervals (*τ* = 13)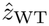approaches the steady state, *z*^*^.

**FIG. 4.**
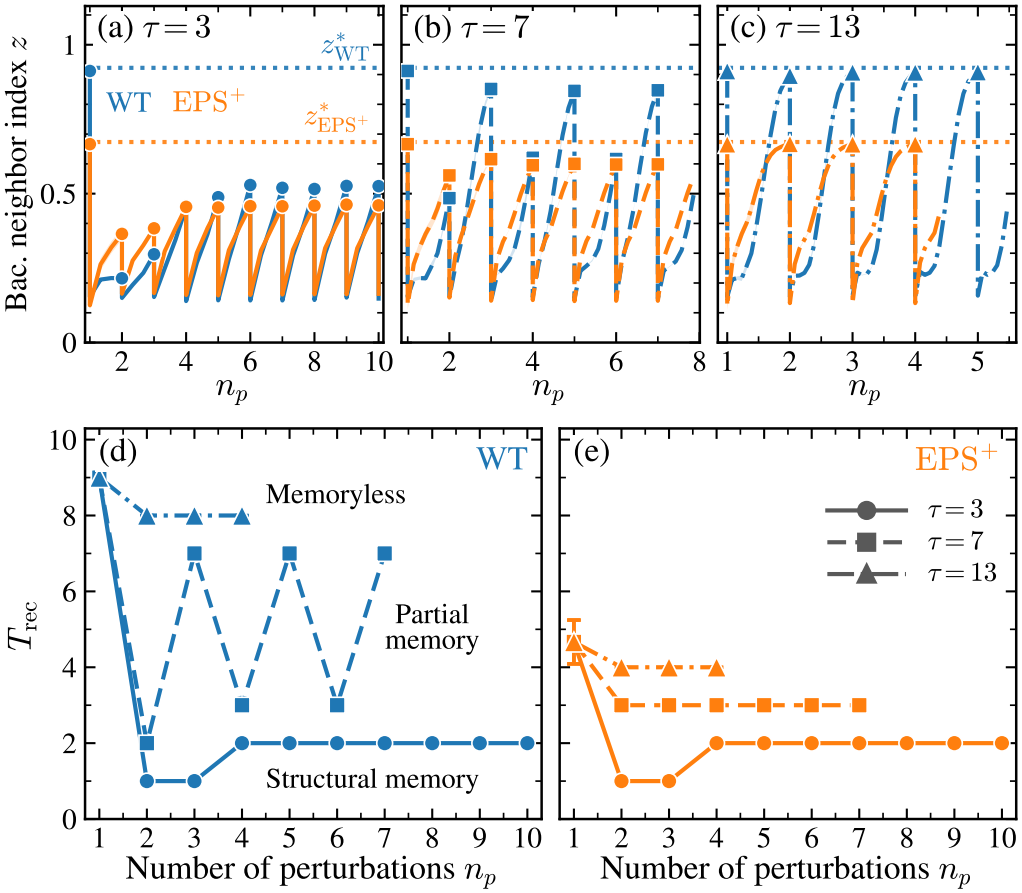
Biofilm recovery dynamics under periodic stress. (a)–(c) Bacterial neighbor index *z* for WT and EPS^+^ versus time for repeated stress perturbations at *τ* = 3, *τ* = 7, and *τ* = 13 intervals. At short stress intervals (panel a), *z* saturates to a terminal value away from the unperturbed steady state shown with dashed line. At intermediate intervals (panel b), *z* oscillates between two terminal values with repeated stress perturbations. At long intervals (panel c), *z* returns to its unperturbed value before the next stress event. Curves represent averages over three independent runs. (d),(e) Recovery times *T*_*rec*_ after each perturbation for the WT and EPS^+^ at those same stress intervals. The WT strategy recovers much faster in subsequent perturbations at short intervals than in the initial perturbation. At intermediate perturbation intervals the WT alternates between long and short recovery times, whereas at long intervals its recovery time is comparable to initial recovery. EPS^+^ stably recovers at all intervals. Data points represent averages over three independent runs.

We observed the same pattern in recovery times. Recovery from subsequent perturbations occurs faster than after the first perturbation, but is structurally different between WT and EPS^+^. At short intervals the recovery time of WT is greatly reduced to levels comparable to the recovery of EPS^+^, at around 2 generations. At intermediate intervals, the WT recovery time fluctuates between short and long recoveries; those fluctuations are maintained over many perturbation cycles (SI Fig. S4), whereas EPS^+^ recovery time remains stable. At long intervals, there is minimal reduction in recovery times for both strategies. The correspondence between the pre-perturbation index and recovery times, shown in SI Fig. S5 for a number of perturbation strengths and intervals, suggests that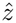is a good predictor of *T*_*rec*_ for all strategies and perturbation strengths.

### Biofilms maintain structural memory of past stress events

The initial stress event acts on the biofilm, which expands at steady state with *z* = *z*^*^, removes cells and thus decreases *z*. During subsequent recovery, the biofilm replenishes the bacteria, increasing *z* to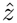before the next perturbation arrives. At short stress intervals,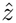stabilizes, which means that future stress events act on a structurally different biofilm than the first one. Hence, the bacterial neighbor index encodes biofilm structure shaped by previous stress experiences. This structural memory is maximally maintained at short intervals and is lost during long recovery periods.

At long stress intervals, the WT fully recovers its outer ring and reaches steady-state growth, so the next perturbation affects the biofilm in the same way as the very first one. The extended recovery period completely erases the structural information of past stress events. At intermediate times, the biofilm cycles through short and long recovery periods, suggesting that it maintains memory partially in every other perturbation. In the first part of the cycle, initial stress reduces the WT to an EPS-rich core, which during the *τ* = 7 generations recovers by growing from within — the remaining cells in the outer ring sense depleted resources and are unable to drive the expansion at a high rate (SI Fig. S6, SI Movie 1). The cells in the interior have a higher likelihood of producing EPS, therefore the recovery proceeds similarly to that of an EPS^+^ strategy. Thus, early in the recovery, the biofilm maintains an EPS-rich structure that makes it less sensitive to the next stress event. At the next perturbation, the biofilm does not undergo a large contraction like in the previous cycle. Cells regain access to fresh resource after the colony has recovered its pre-perturbation size, at which point division at the front resumes. During this interval the biofilm completes its recovery, which erodes its structural memory, and therefore becomes more susceptible to the future stress perturbation.

At short intervals, the WT strategy does not have sufficient time to form the outer ring of dividing cells, instead in the few divisions it has before the next perturbation it has likely only been able to fill holes left behind in its interior. Future perturbations arrive on this WT biofilm that now carries EPS^+^-like structure, allowing it to overcome frequent stress almost as well as EPS^+^, without bearing the cost of increased EPS production, and without a shift in strategy. This WT biofilm that has undergone stress-mediated restructuring is well positioned to eventually resume maximal growth as soon as the perturbations go away (SI Fig. S7).

Figure 5 plots the change in the pre-perturbation bacterial neighbor index relative to its steady-state value,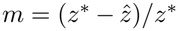, as a function of the perturbation interval, for perturbation strengths *θ* = 3, 4, 5 and 6. Where the index fluctuates, we include all values, represented by shaded regions. We fit these data to an exponential decay curve *m* ∼*C* exp(−*τ/τ*_*D*_) where *τ*_*D*_ characterizes the memory persistence time that increases with *θ* (see SI Table S1). The structural memory *m* persists longer in biofilms subjected to strong stresses, while showing an exponential-like decay with *τ* . Thus, the advantage that EPS^+^ strategy confers is reduced for strong perturbations at long intervals, while being capped at short intervals by structural memory.

**FIG. 5.**
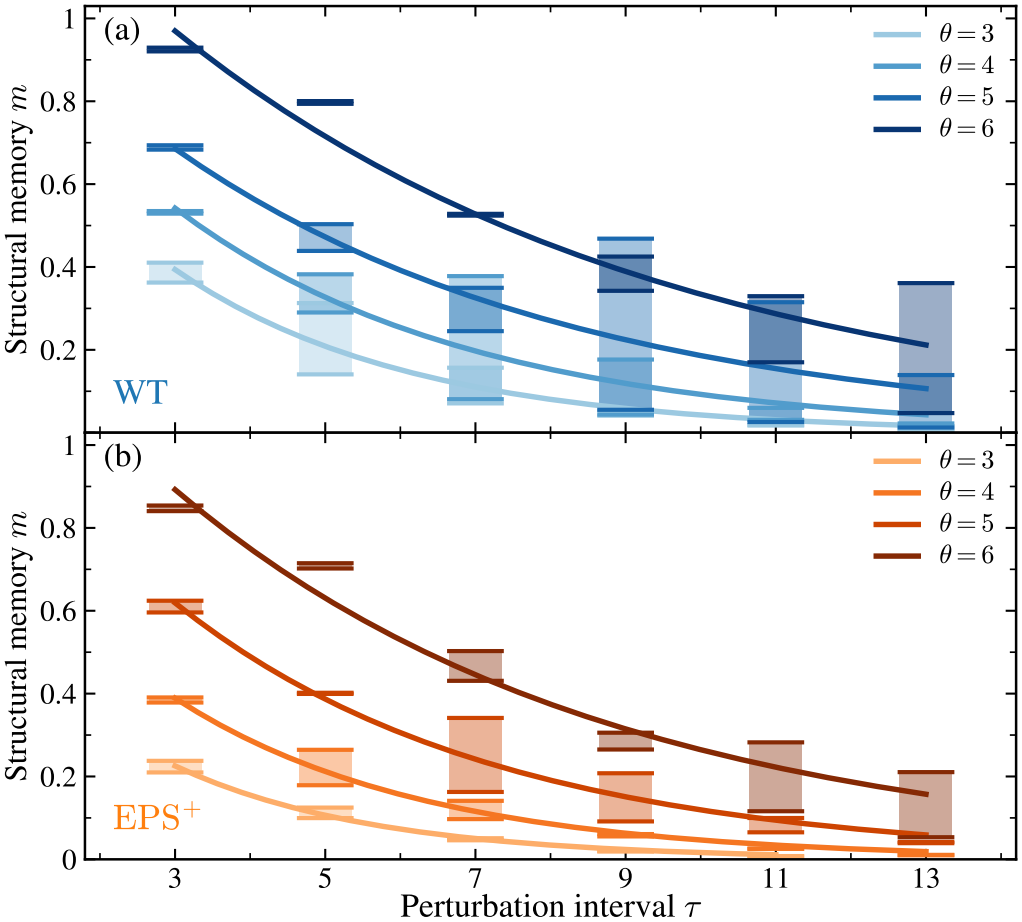
Structural memory in periodic stress decays exponentially with the stress interval. Normalized deviation of the pre-perturbation neighbor index from its unperturbed steady state, 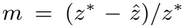as a function of *τ* for (a) the WT and (b) EPS^+^. Solid curves are fits to *m* ∼*C* exp(−*τ/τ*_*D*_ ). The persistence time *τ*_*D*_ increases with *θ* (SI Table S1). Shaded regions mark the range of oscillations in 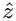.

## DISCUSSION

We have built a simulation of a 2-dimensional biofilm growth and applied it to assess the fitness tradeoffs of EPS expression in periodic stress. We compared the growth and recovery dynamics of biofilms using two different growth strategies: while the WT strategy shows a large fitness advantage over EPS^+^ in the absence of stress, EPS overexpression confers a strong benefit during stress periods. Upon repeated stress perturbations, the biofilm undergoes stress-driven restructuring that depends on the interval at which stress occurs. In environments with frequent stress, we found that WT biofilms stably maintain a larger EPS content that makes them less susceptible to future stress perturbations. This effect points to the emergence of *structural memory* in actively growing biofilms subject to fluctuating stress.

In contrast to phenotypic switches that can produce distinct cellular states which persist for many generations [34–36], in our model bacteria respond to the locally available resource levels; they do not maintain those choices beyond one generation. Random force chains generated during biofilm growth displace bacteria to a new location within the biofilm where a cell responds to local resource concentrations *de novo*. Thus, individual bacteria in our model do not carry a memory mechanism; structural memory is accumulated at the level of the biofilm with each stress event, and decays during recovery. Under frequent stress, structural memory caps the fitness cost of the WT strategy when compared to a strategy that upregulates EPS production, while allowing the WT to maintain its growth advantage during long intervals. We therefore expect that in randomly structured environments that consist of both short and long stress intervals, structural memory provides a fitness advantage that can be selected on [37, 38].

The tradeoff between growth and EPS production is one of many factors that determine survival in hostile environments. Here, we chose a specific decision biasing strategy for the WT; this strategy is subject to further evolutionary tuning under stress selection. We modeled a uniform, non-diffusing resource that is depleted through biofilm growth alone. While more realistic substrates are diffusion-limited [39, 40], our model even without diffusion produces a resource gradient that can drive the spatial partitioning between dividing and EPS-producing cells. Similarly, in our model stress acts uniformly on every cell, which is a robust test for EPS-mediated protection since limited penetration would shield interior cells regardless of local EPS concentrations.

The microenvironment in which the biofilm is formed and subsequently grows can additionally change these tradeoffs [14]. Extending our model to contain one or more spatially structured and/or co-dependent resources as well as deliver local stress perturbations provides an avenue toward embedding the model into more complex surroundings. Additionally, PA, as well as other species, engages in quorum sensing to coordinate EPS production, biofilm growth, and antibiotic tolerance [41–44]. While our minimal model does not include cell-to-cell signaling, quorum sensing can be incorporated through coupling an additional layer on which small signaling molecules can diffuse. Further, by incorporating strategy shifts as mutation events during division, our model can be used to study the competition between different growth strategies within a biofilm subject to fluctuating stress. One interesting outcome is to achieve a structured community where each component retains its strategy due to local selection rules anchored by a shared public good [27]. Finally, in our simulation we observed the formation of satellite aggregates during stress events at late times, that quickly re-absorb into the larger biofilm during recovery (SI Movie 1). The conditions under which stress-induced biofilm fracturing occurs, and its role in biofilm dispersal under stress [45], are left for future work.

Our results on fitness tradeoffs in spatially structured biofilms under periodic stress carry direct implications for antibiotic treatments, as standard dosing protocols apply antibiotics at fixed intervals. Our results suggest that the interval between doses can qualitatively alter the biofilm’s structural response. Frequent dosing drives the accumulation of structural memory, which represents a form of collective tolerance that is distinct from mechanisms like persister formation or phenotypic switching [46, 47].

## ACKNOWLEDGEMENTS

This work was supported by funding from RCSA CS-CSA-2023-097 and the Sloan Award to AEP.

## SUPPLEMENTAL MATERIAL

**FIG. S1.**
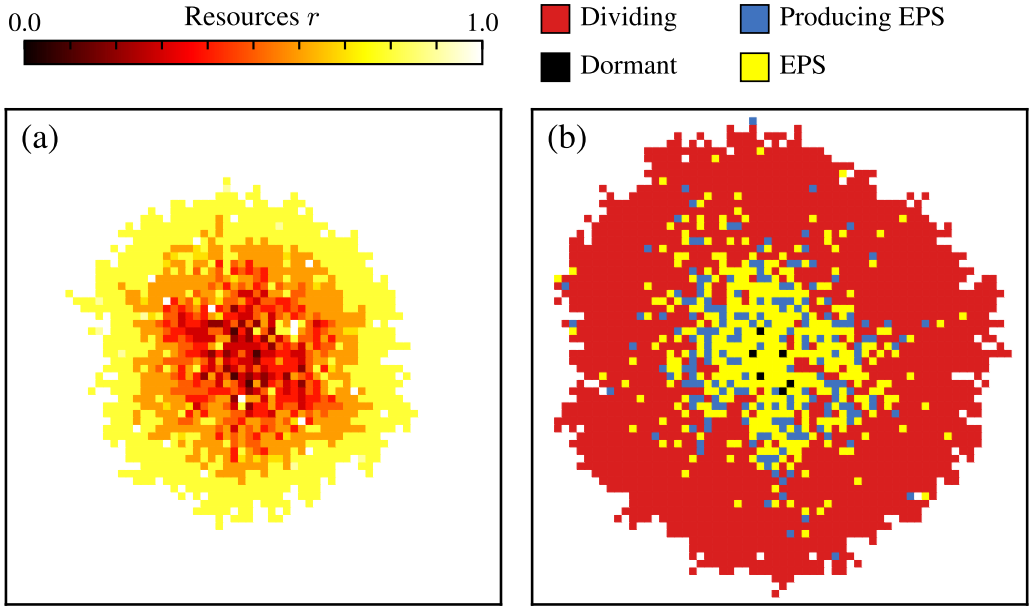
Resource-mediated phenotypic heterogeneity. (a) Resource field, with relative resource levels within an interval [0, 1]. (b) Biofilm lattice carrying cells and EPS.

**FIG. S2.**
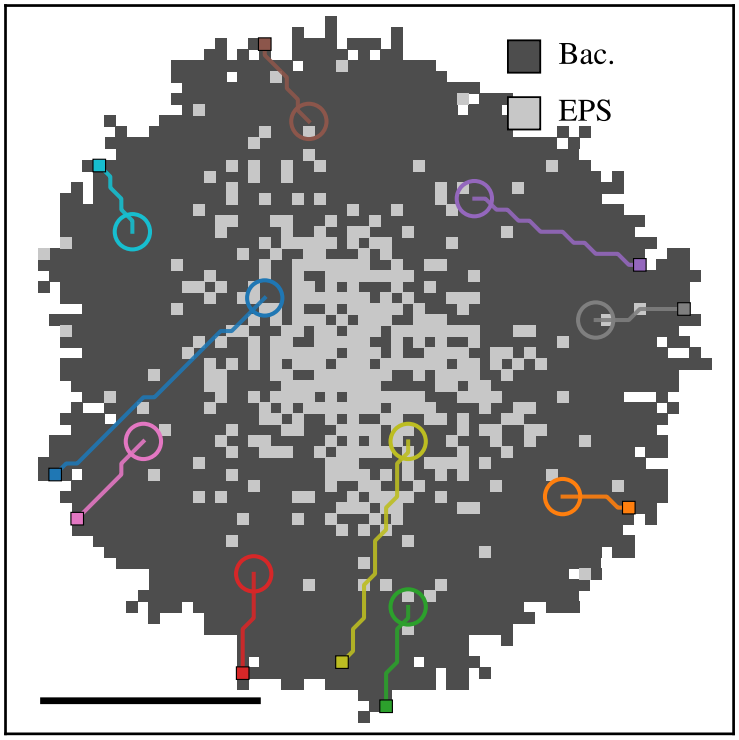
Shoving algorithm. A bacterium that divides or produces EPS generates a random force chain to create an adjacent empty space.

**FIG. S3.**
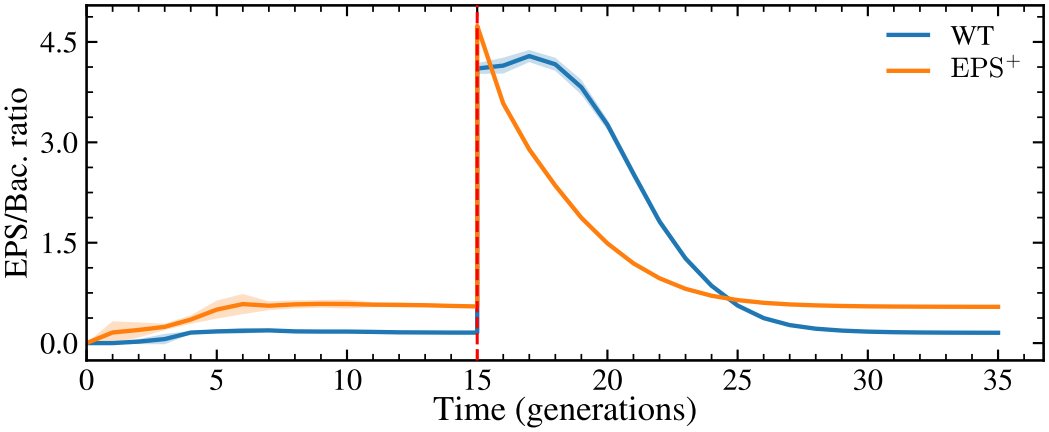
EPS to bacteria ratios for the WT and EPS^+^ strategies, growing from a small inoculum at time 0, reaching steady-state growth in about 10 generations, then recovering from a stress event applied at 15 generations. Solid curves represent averages over three independent runs. Shaded areas correspond to standard errors.

**FIG. S4.**
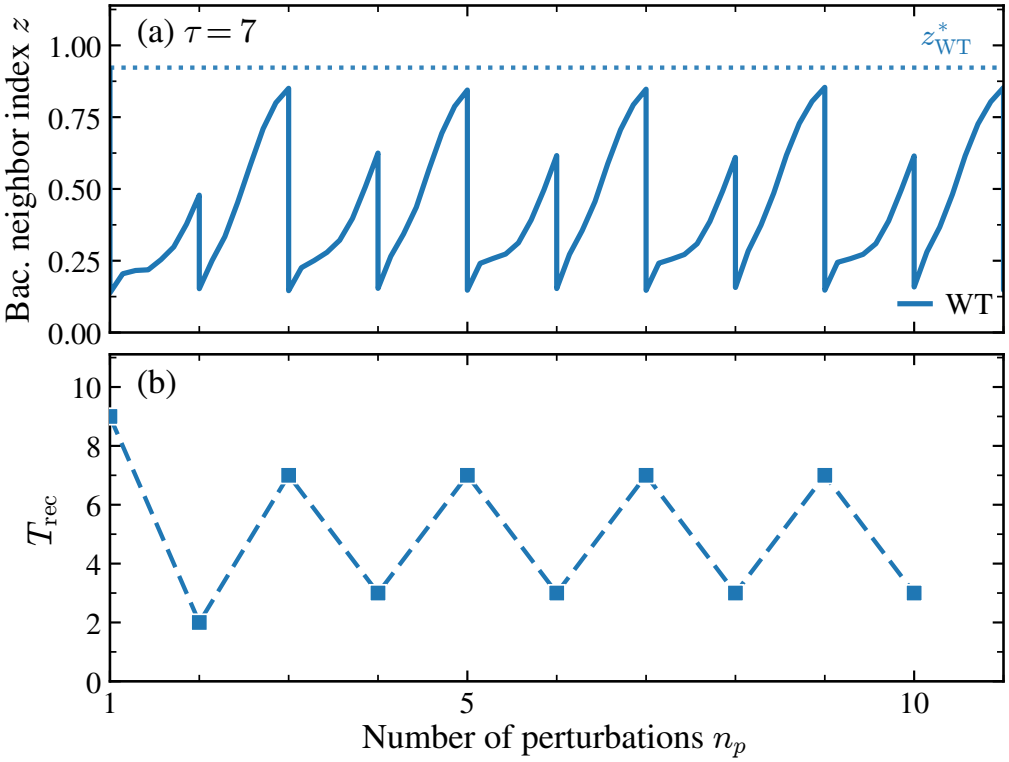
Pre-perturbation neighbor index,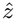, and recovery time, *T*_*rec*_, stably fluctuate in periodic stress at intermediate intervals. Here, *θ* = 4 and *τ* = 7. Dashed horizontal line displays the reference steady-state value *z*^*^ for the WT strategy.

**FIG. S5.**
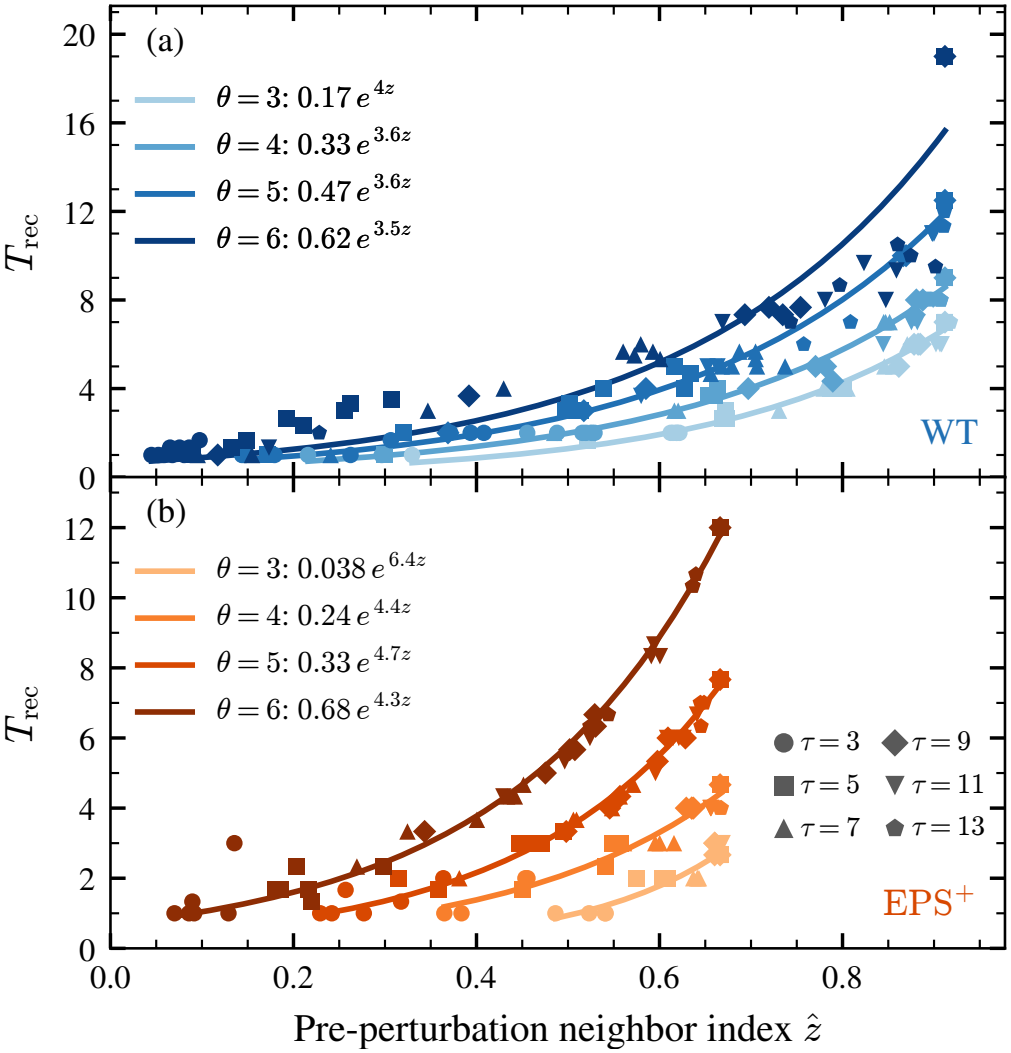
**Recovery times** *T*_*rec*_ across stress perturbations of varying strength *θ* and interval *τ* monotonically scale with the pre-perturbation structural neighbor index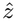. Solid curves show exponential fits to data.

**FIG. S6.**
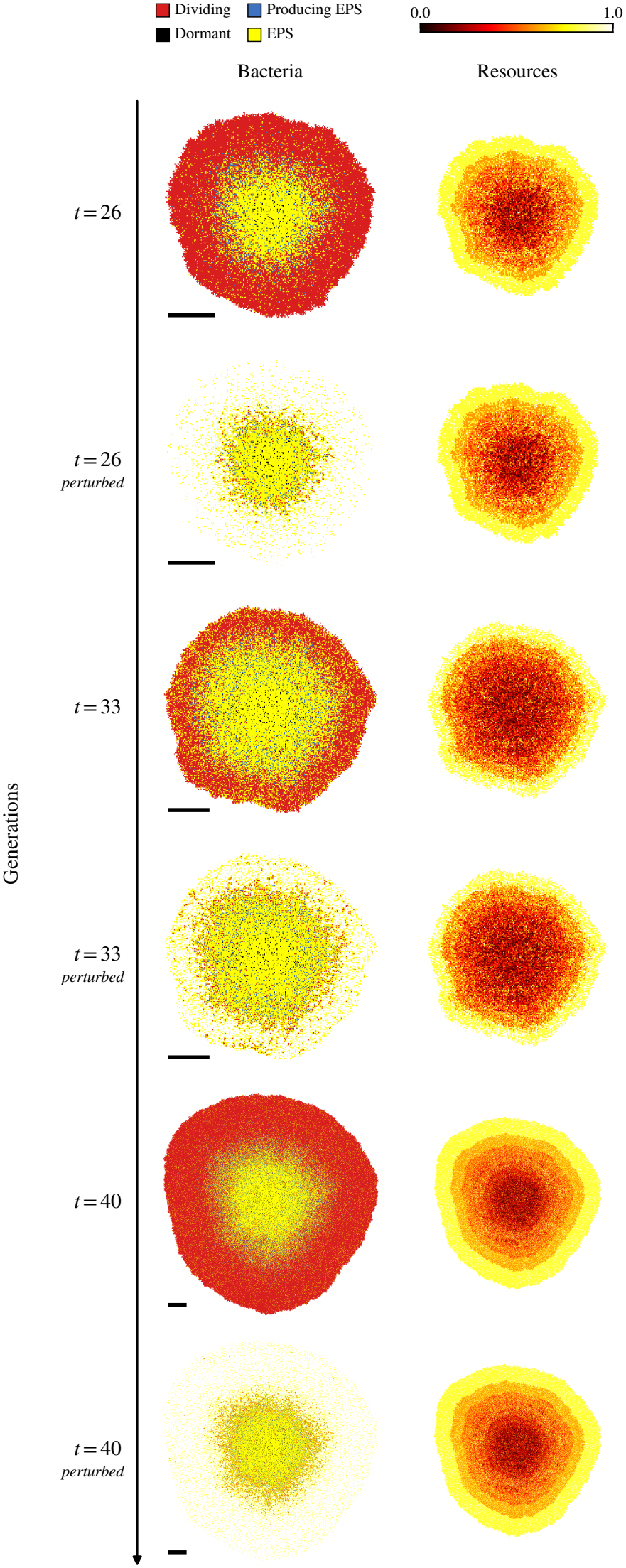
Fixed time slices of WT strategy biofilm and corresponding resource availability before and after *θ* = 4 stress events at *τ* = 7 intervals.

**FIG. S7.**
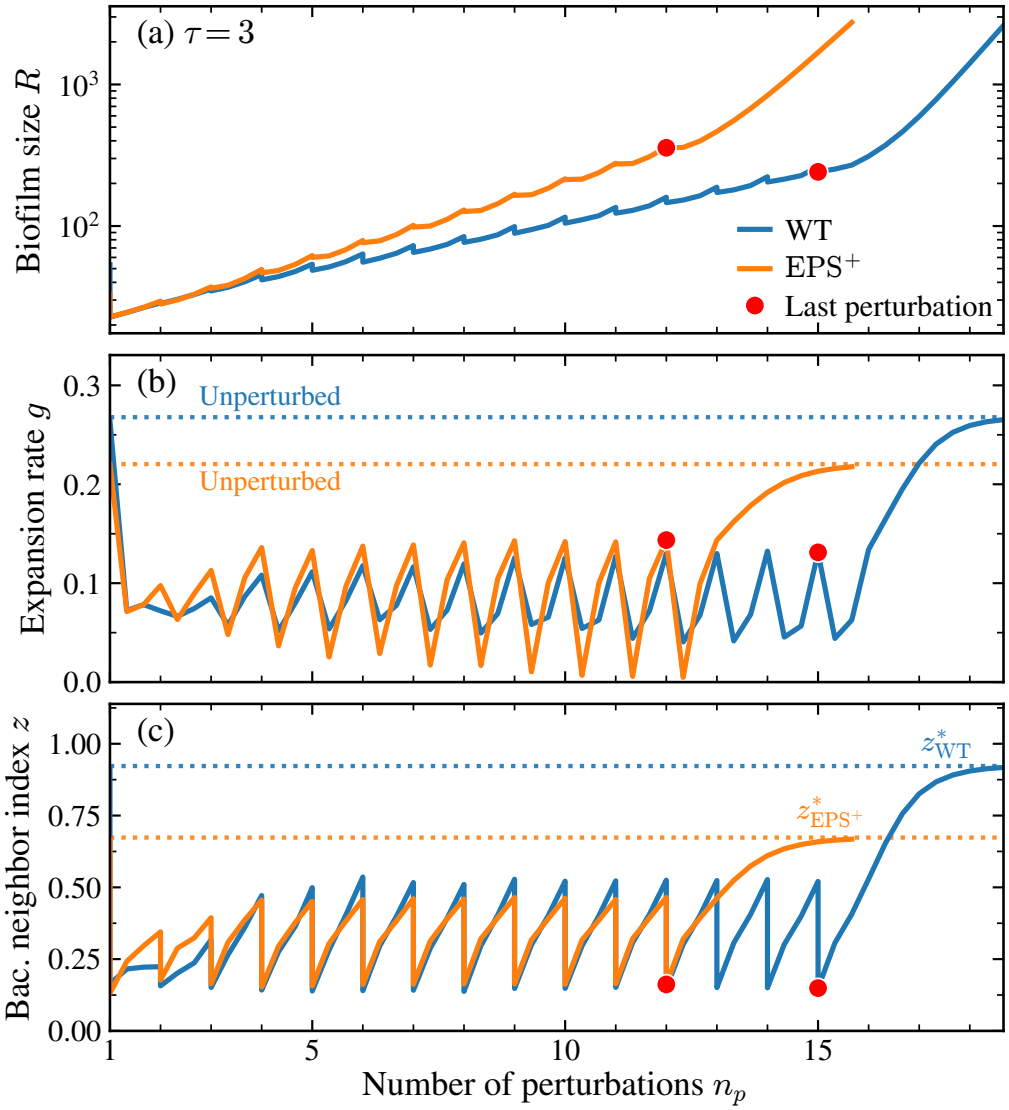
Biofilm growth dynamics for *θ* = 4, *τ* = 3 periodic stress. The pre-perturbation index,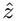, for WT saturates to a value similar to that of EPS^+^. After perturbations are removed, *z* returns back to its respective steady-state, *z*^*^.

**TABLE S1.** Memory persistence time (in generations), as a function of perturbation strength *θ* obtained by an exponential fit to data in Fig. 5.

| *θ* | *τ*<sub>*D*</sub><sup>*WT*</sup> | *τ*<sub>*D*</sub><sup>*EPS*<sup>+</sup></sup> |
|---|---|---|
| 3 | 3.15 | 2.66 |
| 4 | 3.95 | 3.29 |
| 5 | 5.37 | 4.25 |
| 6 | 6.57 | 5.76 |

**TABLE S2.**
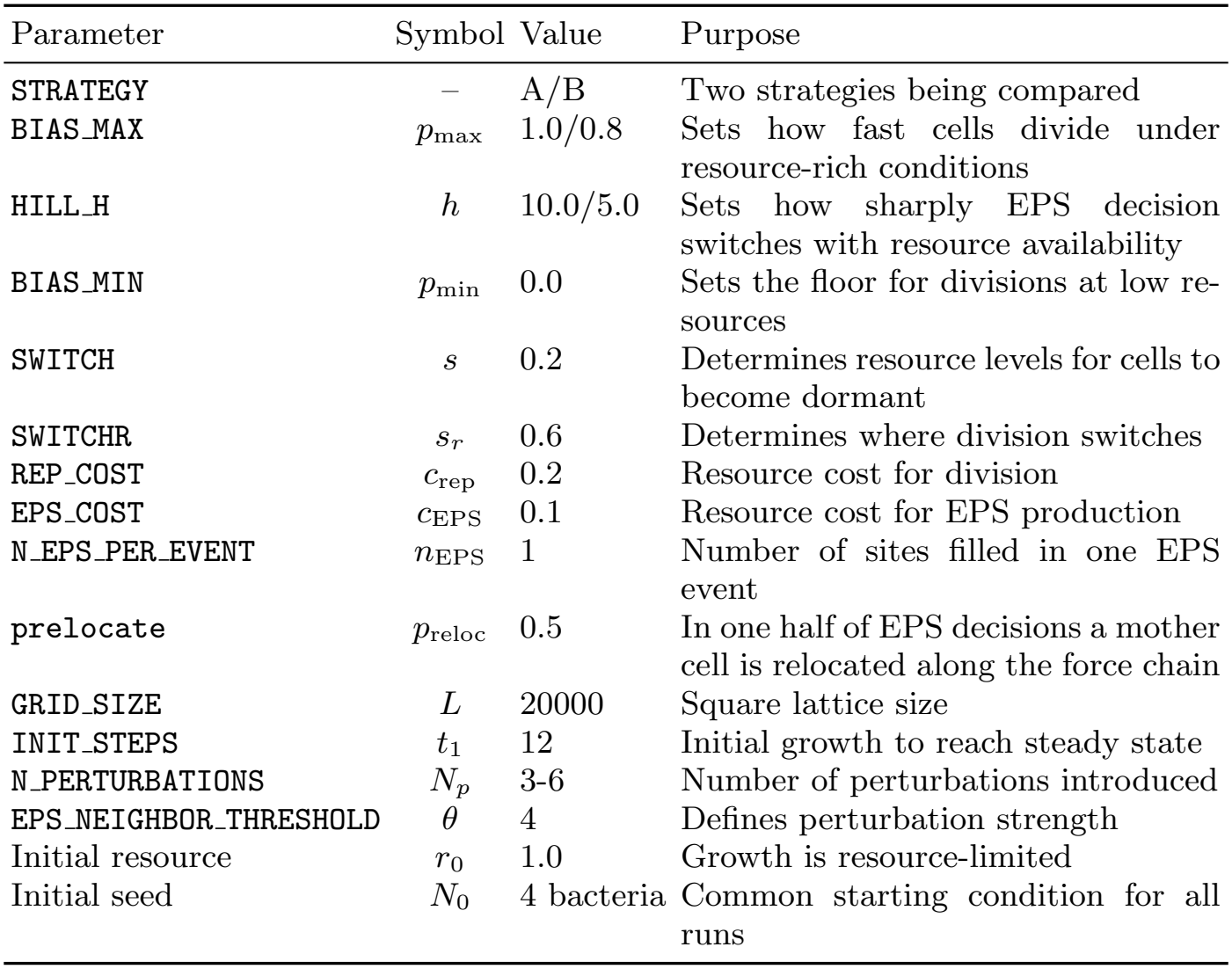
Simulation parameters.

| Parameter | Symbol | Value | Purpose |
|---|---|---|---|
| STRATEGY | – | A/B | Two strategies being compared |
| BIAS_MAX | *p*<sub>max</sub> | 1.0/0.8 | Sets how fast cells divide under resource-rich conditions |
| HILL_H | *h* | 10.0/5.0 | Sets how sharply EPS decision switches with resource availability |
| BIAS_MIN | *p*<sub>min</sub> | 0.0 | Sets the floor for divisions at low re-sources |
| SWITCH | *s* | 0.2 | Determines resource levels for cells to become dormant |
| SWITCHR | *s*<sub>*r*</sub> | 0.6 | Determines where division switches |
| REP_COST | *c*<sub>rep</sub> | 0.2 | Resource cost for division |
| EPS_COST | *c*<sub>EPS</sub> | 0.1 | Resource cost for EPS production |
| N_EPS_PER_EVENT | *n*<sub>EPS</sub> | 1 | Number of sites filled in one EPS event |
| prelocate | *p*<sub>reloc</sub> | 0.5 | In one half of EPS decisions a mother cell is relocated along the force chain |
| GRID_SIZE | *L* | 20000 | Square lattice size |
| INIT_STEPS | *t*<sub>1</sub> | 12 | Initial growth to reach steady state |
| N_PERTURBATIONS | *N*<sub>*p*</sub> | 3-6 | Number of perturbations introduced |
| EPS_NEIGHBOR_THRESHOLD | *θ* | 4 | Defines perturbation strength |
| Initial resource | *r*<sub>0</sub> | 1.0 | Growth is resource-limited |
| Initial seed | *N*<sub>0</sub> | 4 bacteria | Common starting condition for all runs |

## Methods

### Initialization

The biofilm is simulated on an 8-connected square lattice with a fixed edge boundary. Grid size *L* is determined ahead of the run and is chosen to be large enough (*L* = 12, 000 to 20, 000) to accommodate colonies that grow across several thousand lattice spacings over the course of a simulation, without reaching the boundary. Each lattice site contains one of three states: empty, occupied by a bacterium, or occupied by extracellular polymeric substance (EPS). A scalar resource field is initialized uniformly to *r*_0_ = 1. The simulation is seeded with *N*_0_ = 4 bacteria arranged in a 2 × 2 block at the center of the grid. Independent runs are initialized with a different random number generator seed.

### Cellular decision rules

At each discrete time step, every bacterium reads its local resource concentration *r*(*x, y*) and makes one of three choices: enter dormancy, reproduce, or produce EPS, according to Hill-function probabilities:

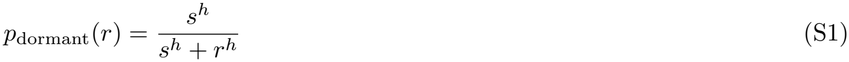

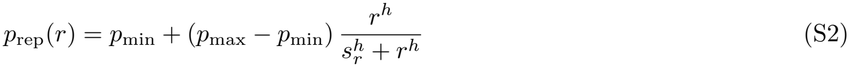

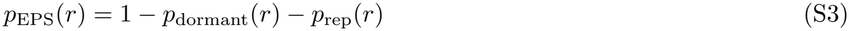

where parameters are set according to Table S2. We compare two strategies: Strategy A (WT in the main text), which has sharply switching, reproduction-dominant probabilities, and Strategy B (EPS^+^ in the main text), which allocates higher probability to EPS production at intermediate nutrient levels. Each bacterium makes exactly one choice per time step.

### Resource uptake

Reproduction depletes the local resource by 0.2 units; EPS production depletes it by 0.1 units. Resource is consumed at the time of decision before choice execution. All bacteria read the resource field and commit to their choices simultaneously. The mechanical execution of those choices is then carried out sequentially in a random order. This separation models the biological situation in which the biochemical commitment to divide occurs on a timescale shorter than the mechanical rearrangement of the colony, and individual division events are not clock-synchronized.

We note that although EPS production consumes less resource per event than division, the two actions are mutually exclusive, so each EPS production event comes at the expense of a division. The cost of matrix production in the model enters the dynamics through the reduction in growth rate rather than through resource depletion.

### Pathfinding

When a bacterium must place a new cell, the algorithm finds a path to the nearest empty site using straight-line ray casting. A random angle *ϕ* is drawn uniformly from [0, 2*π*), and two rays are fired simultaneously from the bacterium’s position in opposite directions, *ϕ* and *ϕ* + *π*. The rays advance in lockstep using a digital differential analyzer (DDA), stepping through lattice sites along the straight line. Whichever ray reaches an empty site first determines the shoving direction; the path from the bacterium to that empty site along the ray is recorded.

If both rays hit the grid boundary without finding an empty site, a new random angle is tried.

### Shoving mechanics

Once a path is found, all cells along the path are shifted one position toward the empty end: the content of each cell is copied to the next cell along the path, starting from the empty end and working back toward the source. During a cellular division event, the daughter cell is placed at the nearest site to the mother, while the mother cell remains at its original position. This displaces the entire chain of occupied cells outward by one lattice spacing. Each EPS production event places one EPS site. With probability 0.5, the bacterium uses a “relocate” variant of the shove: the entire chain including the mother cell advances one step, and the vacated source position is filled with EPS. The bacterium ends up at an adjacent lattice site and the EPS is deposited behind it. This models the process in which a bacterium secretes EPS and is pushed forward by the growing matrix.

### Shove ordering

The execution order of shoves within a time step is a uniform random permutation of all bacteria that chose to act. This ordering does not systematically favor inner or outer bacteria. Because shoves modify the grid sequentially and each shove sees the grid as modified by all prior shoves, bacteria that have been displaced by an earlier shove are tracked via a displacement index grid and current-position arrays.

### Stress perturbation

A perturbation removes all bacteria that have fewer than a threshold number of EPS neighbors in their 8-connected neighborhood. The perturbation is applied instantaneously between time steps.

### Simulation

The simulation proceeds in three phases: (1) growth for an initial number of time steps *t*_1_, without perturbation; (2) *N* cycles of perturbation followed by *τ* recovery time steps; (3) a final recovery period after the last perturbation.

### Output

The full biofilm state (cell type and most recent action of each bacterium) and the resource field are saved as compressed arrays at every time step, including immediately before and after each perturbation event.

## Code availability

Simulation code is available upon request and will be uploaded to a publicly-accessible code repository at the time of publication.

## Notes

### Competing Interest Statement

The authors have declared no competing interest.

